# Structure-Informed Scoring Bridges the Generation–Selection Gap in Antibody–Antigen Structure Prediction

**DOI:** 10.64898/2026.12.21.775951

**Authors:** Yubeen Kim, Bonjae Ku, Seeun Kim, Jaekyun Park, Hahnbeom Park, Chaok Seok

**Author notes:** Equal contribution (Yubeen Kim, Bonjae Ku, Seeun Kim, Jaekyun Park).

## Abstract

Protein co-folding models often sample accurate antibody–antigen complex structures, yet their confidence scores fail to reliably identify them, exposing a gap between structure generation and candidate selection. In particular, original confidence is more sensitive to variation across seeds than to structural differences among diffusion samples within a seed. Extending prior work on structure-informed rescoring, we introduce **ReCon**, which reconstructs a candidate-specific representation from each full-complex structure while preserving its interchain geometry for confidence evaluation. By scoring candidates with separately reconstructed representations, ReCon improves overall ranking and exhibits stronger discrimination among samples generated within the same seed. Uncertainty in the original pair representations further identifies targets likely to benefit from rescoring, enabling selective application at reduced computational cost. Together, these results establish full-complex, candidate-conditioned representation reconstruction as a practical, uncertainty-guided approach to improving antibody–antigen structure selection.

## 1 Introduction

Antibody–antigen structure prediction remains challenging despite recent advances in protein co-folding [1, 2]. While current co-folding models typically generate multiple candidate structures for a given target, practical prediction requires not only generating correct binding poses but also reliably identifying them among plausible alternatives [3, 4]. Consistent with recent benchmarks reporting weak confidence discrimination among generated antibody–antigen poses [5–9], our analysis of 3.33 million predictions across three co-folding models—AlphaFold3, Protenix-v2 (hereafter Protenix), and OpenDDE [3, 4, 10]—exposes a substantial generation–selection gap (Figure A1). Across all three models, most of the gain over random selection arises from selecting better seeds, whereas discrimination among diffusion samples within the same seed remains near random. These observations suggest that a significant fraction of prediction failures may be recoverable by improving how sampled structures from the same seed are evaluated.

Prior work suggests that candidate structures can themselves provide information for improved evaluation. AF3Score [11] directly evaluates a candidate by supplying it through the AlphaFold3 template module and recomputing the model representation before confidence evaluation. More generally, we refer to this use of candidate conditioning to improve confidence-based ranking as structure-informed rescoring. We view this procedure through the lens of *representation reconstruction*: conditioning the model on a candidate structure replaces the shared representation used during generation with one that incorporates candidate-specific structural information. Here, we refer to the main representation-processing modules preceding the structure module as the *trunk*, including the template, MSA, and Pairformer modules in AlphaFold-like architectures (Figure 1). Building on the Protenix and AF3Score implementations [4, 11–13], we extend this training-free approach to full-complex conditioning, supplying the complete antibody–antigen complex structure through the template module with the original MSA features. This preserves candidate-specific interchain geometry during representation reconstruction; we refer to this approach as ReCon (Figure 1).

**Figure 1:**
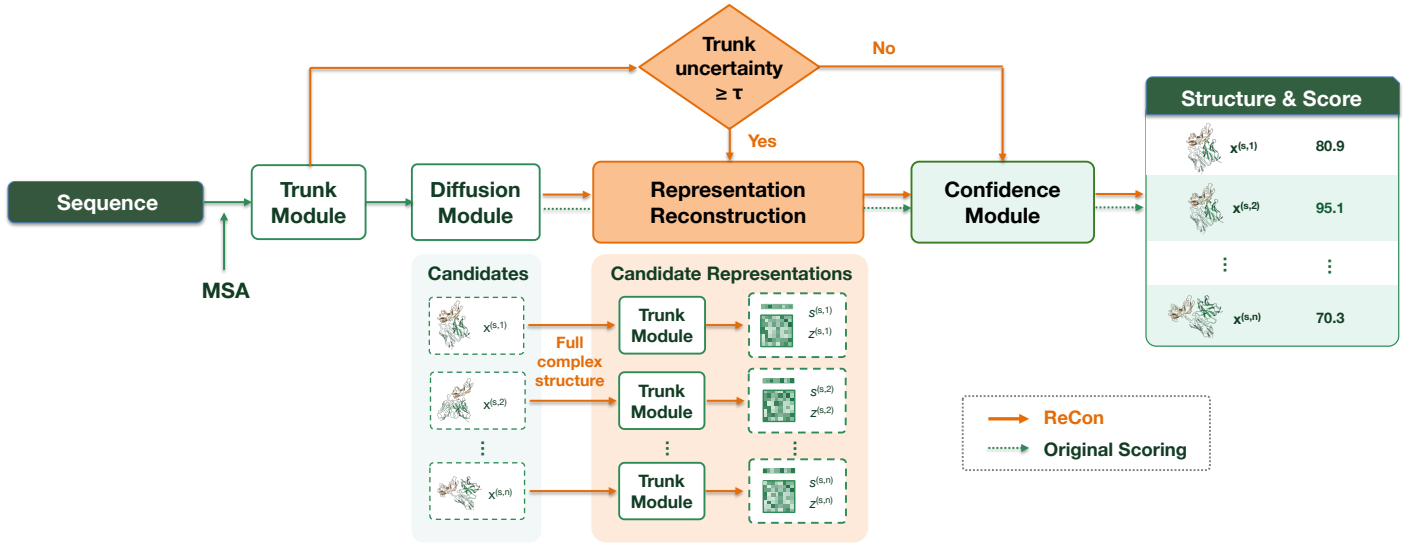
Workflow of uncertainty-guided structure-informed rescoring with representation reconstruction (ReCon). The trunk generates a seed-level representation shared across diffusion candidates *x*^(*s,i*)^, while uncertainty is computed on the original pair representations. For low-uncertainty targets, candidates are scored using this shared representation; for high-uncertainty targets, each candidate is supplied as a full-complex template structure with the original MSA features to reconstruct a candidate-specific representation before confidence evaluation. We refer to this full-complex candidate-conditioned reconstruction and rescoring procedure as ReCon (Appendix A.4).

Our contributions are:

- **Full-complex candidate-conditioned rescoring**. We introduce ReCon, which reconstructs a candidate-specific representation from each full-complex structure together with MSA information while preserving interchain geometry. ReCon improves candidate ranking through stronger within-seed discrimination, with the resulting target-level gains arising primarily from replacing incorrect top-1 selections with acceptable- or medium-quality structures. Analysis of the reconstructed representation links these gains to candidate-specific interface information encoded before confidence evaluation.
- **Uncertainty-guided selective rescoring**. We show that uncertainty in the original trunk representation identifies targets for which confidence ranking is less reliable and rescoring is most beneficial. This enables selective application of the additional computation while retaining most of the ranking improvement.

## 2 Results & Discussion

### 2.1 Structure-informed rescoring improves ranking through candidate-level discrimination

Across the three co-folding systems in our benchmark (Appendix A.2), 93.7–96.4% of targets contained at least one CAPRI acceptable-or-better prediction [14, 15], yet only 58.5–66.6% had such a structure ranked first (Appendix A.3; Figure A1). This discrepancy was particularly pronounced when sampling was expanded within a seed: additional diffusion samples substantially improved best-sample success rate but yielded only limited gains under original Protenix ranking, revealing weak discrimination among samples from the same seed. Decomposing top-1 selection gains over random selection reveals that gains arise mainly from seed selection, while within-seed sample selection remains near random across all three models (Appendix A.5, Table 1). Because AF3-style architectures compute the trunk before diffusion, structurally distinct samples from the same seed share the same seed-level trunk representation, which we denote as *z*_seed_.

**Table 1:** Original confidence gains over random selection primarily through seed selection. For each target, the top-1 gain over random selection from the 10,000 generated structures is decomposed into seed selection (*r*_*k*_ *− r*) and within-seed sample selection (*y − r*_*k*_) using Eq. (3). Values are percentage-point gains averaged over 111 targets (100 seeds *×*100 diffusion samples per target); brackets denote 95% cluster-bootstrap confidence intervals over targets (2,000 resamples).

|  | Gain over random selection (percentage points) |  |
|  | Seed selection | Within-seed sample selection |
|---|---|---|
| Protenix ranking score | +13.5 [+8.4, +18.7] | +1.3 [−0.5, +3.6] |
| AlphaFold3 ranking score | +11.7 [+7.2, +16.4] | +1.1 [−1.0, +3.6] |
| OpenDDE ranking score | +5.6 [+1.7, +10.0] | +0.0 [−1.3, +1.9] |

We then tested whether rebuilding the trunk for each candidate could improve candidate discrimination. In ReCon, each predicted structure is supplied as a full-complex template together with the original MSA features and rescored using a candidate-specific trunk representation, *z*_sample_. We additionally evaluate two ablations (Appendix A.4): ReCon w/o MSA, in which the full-complex template is retained but MSA features are removed, and an intrachain-only ablation, in which each chain is supplied separately without MSA, removing explicit candidate interchain geometry. Because this procedure requires a separate trunk pass for every candidate, subsequent rescoring analyses use 10 seeds *×* 100 diffusion samples per target, rather than the 100 seeds *×* 100 samples used in Figure A1.

Structure-informed rescoring improves ranking (Figure 2A): across all 111 targets, top-1 acceptable-or-better success rate increases from 59.5% with the original Protenix ranking score to 68.5% with ReCon. ReCon also improves within-seed discrimination: among the 100 samples sharing the same *z*_seed_, original Protenix ranking performs only slightly above random selection (52.7% vs. 51.5%), whereas rescoring with *z*_sample_ reaches 59.2% (Figure 2B).

**Figure 2:**
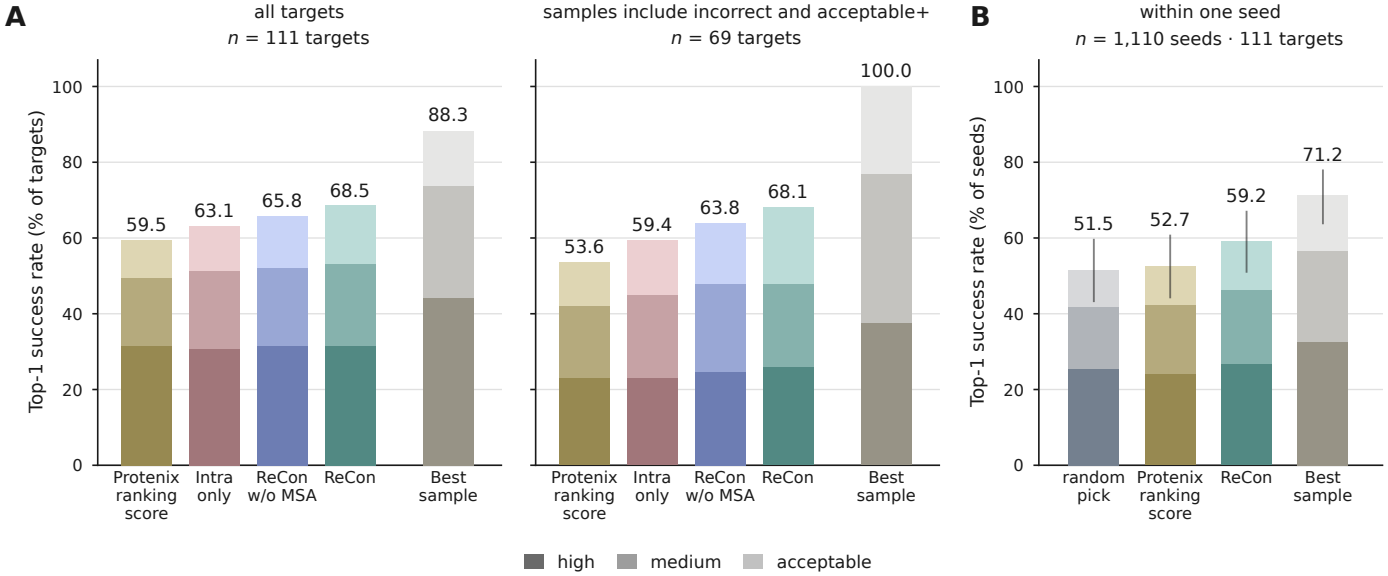
Structure-informed rescoring improves ranking. Top-1 success rates are compared across the original Protenix ranking score, ReCon, and two ablations: *w/o MSA* and *intrachain-only* (Appendix A.4). Success is defined as selecting a CAPRI acceptable-or-better structure, with bars stacked by CAPRI classes. **(A)** Top-1 success for all 111 targets and the 69 targets containing both incorrect and acceptable-or-better structures. The best sample denotes the sampled structure with the highest DockQ among the 10 seeds *×* 100 diffusion samples per target. **(B)** Within-seed top-1 success across all 1,110 seeds, with 100 diffusion samples ranked per seed. The best sample is taken within each seed. Whiskers indicate 95% cluster bootstrap intervals.

This within-seed improvement is consistent with the observed behavior of original confidence (Appendix A.5). Within a seed, structural quality varies substantially while confidence changes little when *z*_seed_ is shared, indicating limited sensitivity to candidate-specific structural variation (Figure A2). Recomputing *z*_sample_ instead allows these structural differences to enter the trunk representation itself. A similar improvement with ReCon on AlphaFold3 predictions indicates that the benefit of candidate-conditioned representation reconstruction is not specific to the pretrained Protenix model (Appendix A.7, Figure A4). Additional top-*K* ranking results and comparisons with existing scoring methods are reported in Table 4.

**Table 2:** The *H*_iface_ gate’s threshold sweep. Targets are ordered by the mean trunk uncertainty of their seeds and rescored highest-first with ReCon, each target ranked as one pool of 1,000 samples. Gain captured is the share of the full-rescoring mean DockQ gain collected at that cut, over all 111 targets at top-1; compute is the share of measured rescoring time accounted for by the admitted targets (Appendix A.8.6), which exceeds their share of targets because cost grows with system size. Mean DockQ gain is computed over all targets; gain captured can exceed 100% because rescoring some confident targets reduces DockQ, and the gate avoids those losses. The benchmark-selected operating point is in bold. The last column is the 95% interval on the difference from rescoring every target, over 4,000 bootstrap resamples of the targets; each resample contributes both the gated result at that cut and the result of rescoring every target, so the interval is on their difference rather than on either gain. The final row reports leave-one-target-out (LOO) evaluation. For each held-out target, the cutoff (searched on a 0.05-bit grid) maximizing mean top-1 DockQ gain was selected using the remaining 110 targets and then applied unchanged to the held-out target. The selected cutoff was highly stable: approximately 4.5 bits was selected in 109 of 111 folds.

| Cut (bits) | Targets rescored | Compute | Gain captured | Mean ΔDockQ | Δ vs every target |
|---|---|---|---|---|---|
| 5.00 | 24% | 24% | 80% | +0.033 | [−0.033, +0.013] |
| 4.75 | 39% | 43% | 115% | +0.047 | [−0.006, +0.019] |
| **4.50** | 49% | 56% | 118% | +0.048 | [−0.001, +0.018] |
| 4.00 | 55% | 61% | 113% | +0.047 | [−0.001, +0.014] |
| 3.50 | 60% | 67% | 112% | +0.046 | [−0.002, +0.014] |
| 3.25 | 66% | 72% | 104% | +0.043 | [−0.002, +0.005] |
| Every target | 100% | 100% | 100% | +0.041 | — |
| LOO-selected (≈ 4.5) | 48% | 56% | 110% | +0.045 | [−0.006, +0.016] |

**Table 3:** Rescoring cost against input token count. Median model-forward time per candidate on an NVIDIA RTX A5000, summarized over all 111 benchmark targets. Token bins increase geometrically by approximately 1.5*×* per step. A target contains 1000 candidates, so the final column gives the corresponding per-target rescoring time. Checkpoint loading is excluded.

| Tokens | Targets | s / candidate | h / target |
|---|---|---|---|
| ≤ 200 | 4 | 3.7 | 1.0 |
| 200–300 | 17 | 7.6 | 2.1 |
| 300–400 | 37 | 16.2 | 4.5 |
| 400–600 | 28 | 33.4 | 9.3 |
| 600–900 | 18 | 75.4 | 20.9 |
| 900–1300 | 7 | 160.9 | 44.7 |
| Total | 111 |  |  |

**Table 4:**
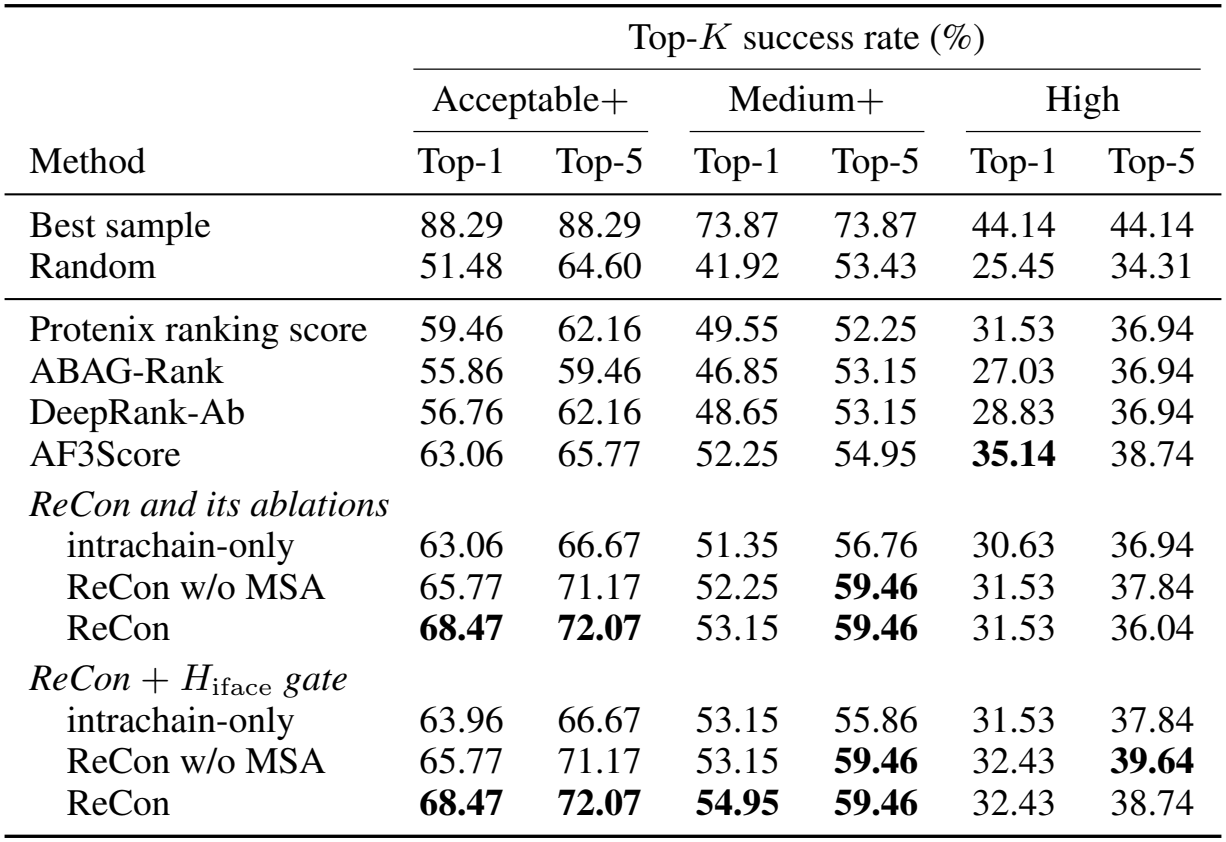
Top-*K* success rate of all scoring methods on the antibody–antigen benchmark (*n* = 111 **targets)**. All scorers rank the same 1,000 Protenix-generated samples per target (100 diffusion samples *×* 10 seeds) in a single ranking, so differences reflect candidate selection rather than candidate generation. DeepRank-Ab and ABAG-Rank are separately trained external scorers, while AF3Score serves as an external score-only baseline using pretrained AlphaFold3 parameters. Candidates are ranked by predicted DockQ for ABAG-Rank and DeepRank-Ab, mean antibody–antigen chain-pair ipTM for AF3Score, and the Protenix ranking score for Protenix, ReCon, and its ablations. Comparisons among ReCon and its ablations keep the Protenix-v2 weights fixed and therefore more directly reflect the effect of conditioning. A target succeeds at Top-*K* if any of its *K* top-ranked samples reaches the indicated CAPRI class; classes are cumulative. *Best sample* (the sampled structure with the highest DockQ among the 1,000 predictions for each target) provides an idealized upper bound, whereas *Random* provides a random selection baseline. The *H*_iface_ gate applies ReCon and its ablations only to high-uncertainty targets and retains the original Protenix ranking otherwise. **Bold**: best method per column. Across CAPRI classes, ReCon yields its clearest improvement over the original Protenix confidence in incorrect-to-acceptable recovery, while gains at the medium and high thresholds are smaller.

### 2.2 Structure-informed representation reconstruction captures candidate-specific interface information

To investigate the representation-level basis of the ranking gains, we examine *z*_sample_ from two complementary perspectives: how interface signals change with sample quality under candidate conditioning, and how their consistency with the candidate interface relates to confidence-based ranking.

#### Candidate conditioning introduces quality-dependent interface information into *z*

Across ReCon and its two ablations, the interface information encoded in *z*_sample_ through candidate conditioning varied with candidate quality. We quantified this information by defining epitope signal (Appendix A.6.1). Full ReCon, which uses an interchain template together with MSA features, increased the epitope signal more for acceptable than for incorrect structures (Figure 3A). Removing either MSA features or explicit interchain template information preserved this trend, although the magnitude of the effect depended on the available conditioning information. The intrachain-only result further suggests that cross-chain information can emerge without explicit interchain template features, yet the mechanism underlying this effect remains unclear.

**Figure 3:**
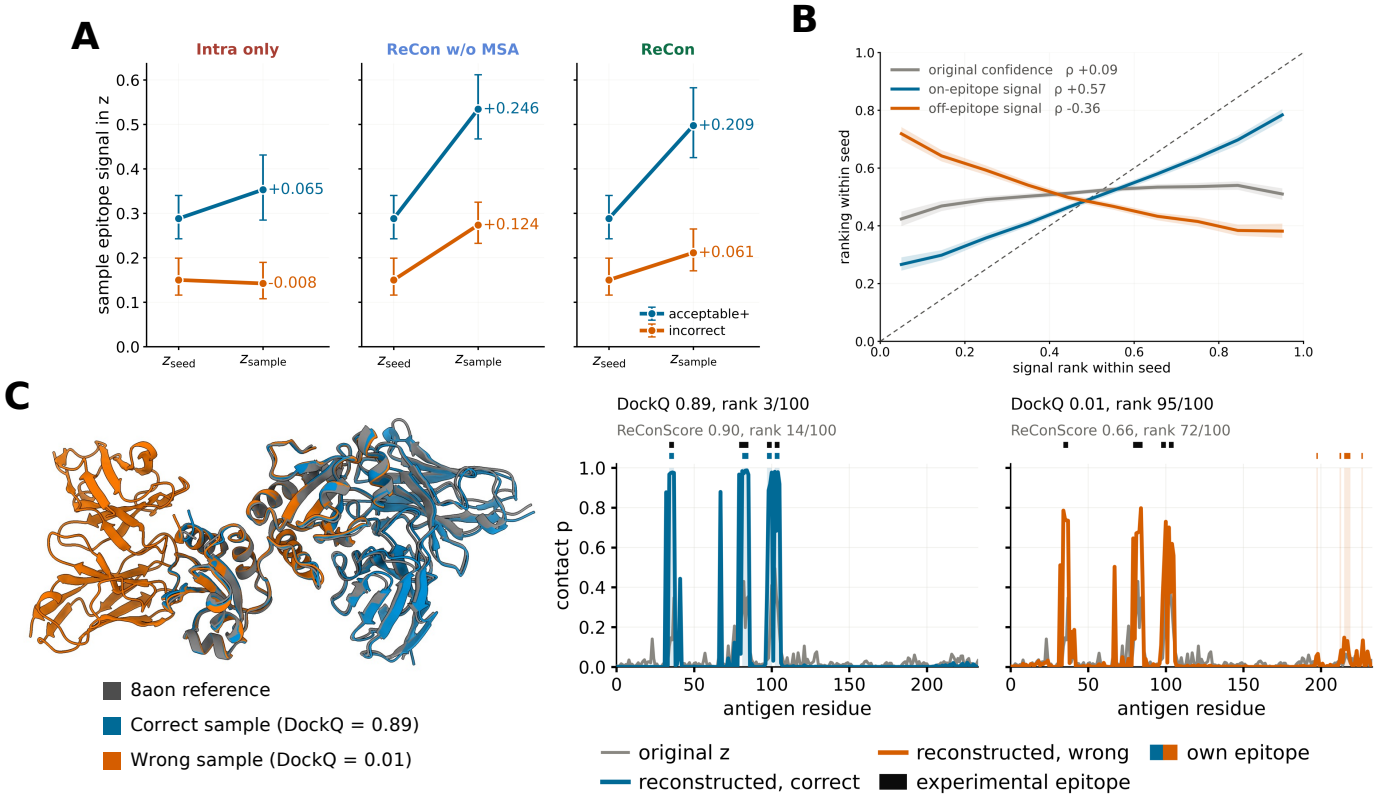
Epitope signal in the pair representation and its relation to ranking. **(A)** Mean epitope signal read from the original pair representation and from the reconstructed representation using each sample as a template, for acceptable (DockQ *≥* 0.23) and incorrect samples, under ReCon and the two ablations. **(B)** Mean within-seed confidence-score rank against epitope-signal rank for on- and off-epitope signals, with the original Protenix ranking score shown in gray. Legend gives within-seed Spearman *ρ*. **(C)** One seed of PDB ID 8aon: per-residue contact probability along the antigen derived from the distogram of *z*_seed_ (gray) and *z*_sample_ for a correct (blue) and an incorrect (orange) sample. Shading marks each sample-defined epitope (residues with interchain contacts within 8 Å); black bars mark the experimental epitope.

#### A consistency-based interpretation of structure-informed rescoring

To examine how candidate-specific *z* supports ranking, we quantified how strongly the reconstructed representation supports each candidate’s proposed interface. We related within-seed rank to signals within (on-epitope) and outside (off-epitope) each candidate-defined epitope (Appendix A.6.1). Under ReCon, candidate rank correlated positively with the on-epitope signal and negatively with the off-epitope signal (Figure 3B). The original Protenix ranking score showed only weak correlations, consistent with its weaker and less selective interface signal. Based on these observations, we ranked candidates using an epitope consistency score computed directly from the reconstructed trunk representation, *z*_sample_, over each candidate-defined epitope. This trunk-only score achieved top-1 success comparable to ReCon, indicating that much of the rescoring information already resides in the structure-informed trunk representation (Appendix A.6.2). In a representative seed from PDB entry 8aon, *z*_sample_ strongly supported the correct candidate’s experimentally matched epitope but showed weaker, partly displaced support for the incorrect candidate (Figure 3C).

### 2.3 Trunk uncertainty identifies when rescoring is beneficial

Since rescoring requires additional computation, we introduce a pre-rescoring signal that identifies when ReCon is likely to help. Specifically, we define trunk uncertainty (*H*_iface_) from the entropy of the original trunk’s interface distance distributions in *z*_seed_ prior to rescoring (Appendix A.8.1). Higher *H*_iface_ is associated with greater opportunity for improved ranking (Figure A5). Because candidates across seeds are ranked jointly and original and rescored scores are not directly comparable without calibration, we gate rescoring at the target level using mean *H*_iface_ across seeds. We use 4.5 bits as a benchmark-selected operating point; threshold sweeps and leave-one-target-out analysis select a nearly identical operating regime (Appendix A.8.5).

Original confidence already achieves 94.7% top-1 CAPRI success in the confident group, close to the 96.5% best-sample success rate, but only 22.2% in the uncertain group despite a best-sample success rate of 79.6% (Figure 4). Rescoring only the uncertain 54 targets and keeping the original Protenix ranking for the rest raises top-1 CAPRI success from 59.5% under original Protenix ranking to 68.5%. This equals the success rate obtained by rescoring all 111 targets, while using 56.5% of the estimated full-rescoring runtime (Appendix A.8.6). The improvement is concentrated in the uncertain group, whose success rate rises from 22.2% to 40.7%; the confident group already achieves 94.7% with original Protenix ranking and shows little additional benefit from rescoring.

**Figure 4:**
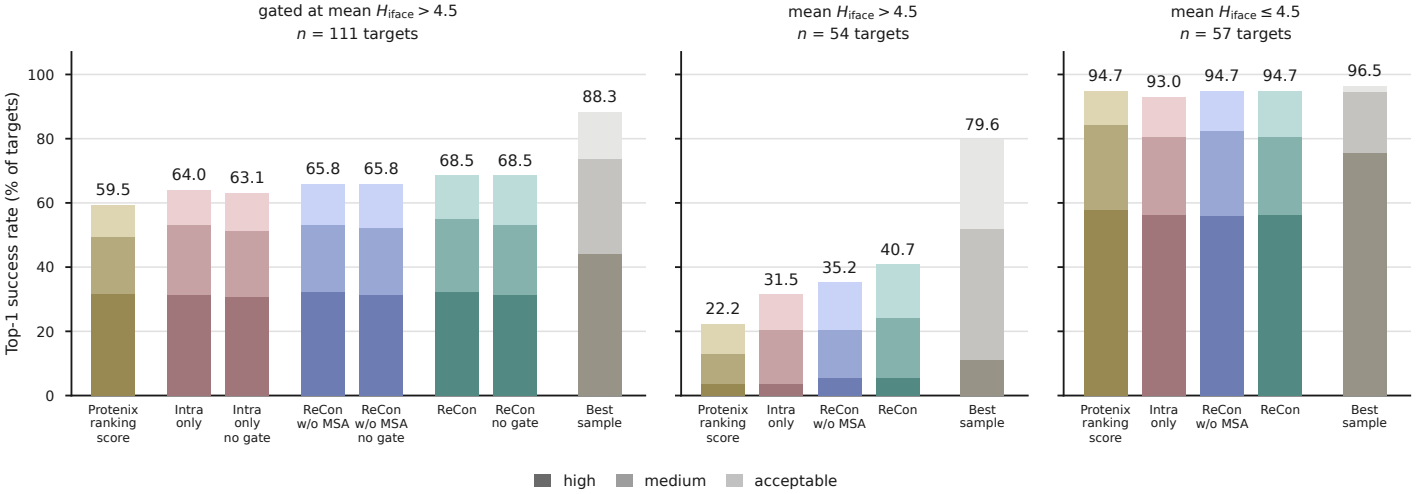
Trunk uncertainty identifies targets that benefit from rescoring. Top-1 success rates for original Protenix, ReCon, and its ablations (Appendix A.4), with bars stacked by CAPRI class. Left: all targets, gated and ungated; middle: mean *H*_iface_ *>* 4.5 bits; right: mean *H*_iface_ *≤* 4.5 bits. Best sample denotes the highest-DockQ prediction per target.

### 2.4 Limitations

- **Why interchain template conditioning works remains unclear**. AF3 and Protenix mask interchain template features during training, yet supplying these previously unseen features at inference improves ranking. Although similar behavior has been reported previously [16, 17], how the pretrained model exploits this information is not yet understood.
- **Rescoring inherits the limits of the pretrained trunk**. Since representation reconstruction relies on the pretrained trunk, its ranking gains depend on whether candidate quality is encoded in *z*_sample_. This limitation is most evident among high-quality candidates and between candidates of similar quality. (Appendix A.11) Finer ranking may therefore benefit from candidate-conditioning features that preserve side-chain-level interface geometry beyond the residue-level geometry provided by the current template module.
- **Score calibration currently limits selective rescoring to the target level**. Uncertainty can be measured at the seed level (Appendix A.8.3), but the original Protenix and ReCon scores are not directly comparable without calibration, so rescoring must currently be gated at the target level.

## 3 Conclusion

Our results show that antibody–antigen co-folding is limited not only by structure generation but also by the ability to rank structures that are already sampled: acceptable-or-better structures are generated for 93.7–96.4% of targets, yet original confidence ranks one first for only 58.5–66.6%. Within a seed, original confidence struggles to distinguish structurally diverse diffusion samples that share the same trunk representation. ReCon addresses this failure mode by rebuilding the trunk representation for each candidate, raising top-1 success to 68.5% without retraining, while trunk uncertainty identifies where rescoring is beneficial, retaining the full gain at 56.5% of the estimated full-rescoring runtime.

## A Technical appendices and supplementary material

### A.1 Related work

#### Generation–selection failures in antibody–antigen co-folding

Recent benchmarks have identified candidate selection as a recurring limitation of antibody–antigen co-folding. Increasing sampling can substantially improve best-sample quality while producing much smaller gains in confidence-ranked predictions [5, 18, 6, 7]. Confidence scores also tend to distinguish target difficulty better than candidate quality within the same target [5, 6]. More specifically, Promera [8] reported weak confidence–quality correlations among diffusion samples generated within the same seed, while Smorodina et al. [9] observed that structural improvements during diffusion sampling are poorly tracked by changes in confidence and suggested the fixed upstream representation as a possible explanation. Our work builds on these observations by characterizing this failure at the representation level and testing whether candidate-specific representation reconstruction can recover within-seed discrimination.

#### Confidence-based candidate ranking and rescoring

AF3 ranks generated structures with a confidence module that combines trunk representations with sampled coordinates, and Protenix-v2 retains this architecture [3, 4]. Because the trunk is computed before diffusion, samples from the same seed share the same trunk representation. Earlier work demonstrated that externally generated antibody–antigen docking poses can be supplied to AlphaFold2 (AF2) as structural templates for refinement and rescoring using an AF2 composite score derived from pLDDT and pTM [19]. AF3Score instead bypasses diffusion and supplies each candidate through both the template module and confidence module, recomputing the trunk per candidate without retraining [11]; however, its default per-chain templates mask cross-chain features and therefore do not explicitly encode candidate interchain geometry in the reconstructed trunk representation. For antibody–antigen complexes, DeepRank-Ab predicts DockQ from atom-level interface graphs, whereas ABAG-Rank uses a DeepSets architecture to rank candidate ensembles from geometric and AlphaFold confidence features [20, 21]. Unlike these separately trained antibody–antigen scorers, ReCon uses the pretrained Protenix-v2 trunk and confidence-head parameters without modification and changes only the structural and MSA information supplied during candidate-specific representation reconstruction. DeepRank-Ab and ABAG-Rank are included as baselines in Appendix A.9.

#### Trunk-derived uncertainty and conditioning

TerraBind uses protein–ligand distogram entropy from the trunk as an intrinsic estimate of binding-geometry uncertainty and a zero-shot affinity signal [22]. Nesso-1 adopts the same uncertainty measure to quantify structural uncertainty and filter high-affinity training examples with uncertain binding geometry [23]. Relatedly, Boltz-Perturb perturbs token embeddings and *z*-derived attention biases at inference time to diversify diffusion trajectories without retraining [24]. Unlike these uses, we employ trunk uncertainty to identify targets where structure-informed rescoring is more likely to improve ranking.

### A.2 Benchmark and inference setup

#### Benchmark models and datasets

We evaluate three co-folding systems — AlphaFold3 [3], Protenix-v2 [4], and OpenDDE [10] — on an antibody–antigen benchmark derived from FoldBench [2]. FoldBench provides a temporally separated, low-homology test set: its targets were released after January 13, 2023, whereas AF3, Protenix-v2, and OpenDDE report training-data cutoffs of September 30, 2021; FoldBench additionally filters homologs against the reconstructed AF3 training set. FoldBench defines examples at the level of individual contacting chain pairs. We instead regroup these annotations into antibody–antigen complexes, treating the complete antibody chain set and the complete antigen chain set as the two interacting bodies. This provides a more biologically meaningful unit for evaluating antibody–antigen recognition, particularly for multichain complexes. We evaluate each predicted complex with DockQ [25], using the antigen as receptor and the antibody as ligand.

To focus evaluation on antibody–antigen interface quality, antibodies are restricted to their Fv regions using ANARCI [26], while antigen chains are otherwise retained. For modeling, unresolved terminal segments in the experimental structure are also removed from the corresponding input sequence, reducing confounding from flexible termini outside the interface of interest. Of the 113 benchmark targets, two (PDB IDs 8oud and 8xnh) could not be processed because of their size, leaving 111 targets in the final benchmark.

#### Model inference

For the extensive three-system sampling benchmark, AlphaFold3, Protenix, and OpenDDE are run with the same precomputed MSAs and with structural templates disabled. Each target is sampled with 100 seeds and 100 diffusion samples per seed, using 10 recycling iterations, for a total of 10,000 models per target per system.

Subsequent analyses focused on Protenix use a reduced sampling setting of 10 seeds and 100 diffusion samples per seed, while keeping the same 10 recycling iterations.

### A.3 Extensive sampling exposes a gap between generation and selection

Extensive sampling reveals a clear generation–selection gap in antibody–antigen co-folding. Across 100 seeds with 100 diffusion samples each, acceptable-or-better structures are present for 93.7–96.4% of the 111 targets across the three co-folding models (Figure A1A). In contrast, selecting a single structure using each model’s original confidence succeeds for only 58.5–66.6% of targets. Even when considering the top 1,000 of the 10,000 generated candidates, success reaches only 73.8–77.5%. Thus, the models frequently generate acceptable antibody–antigen poses that their default ranking scores fail to place near the top.

**Figure A1:**
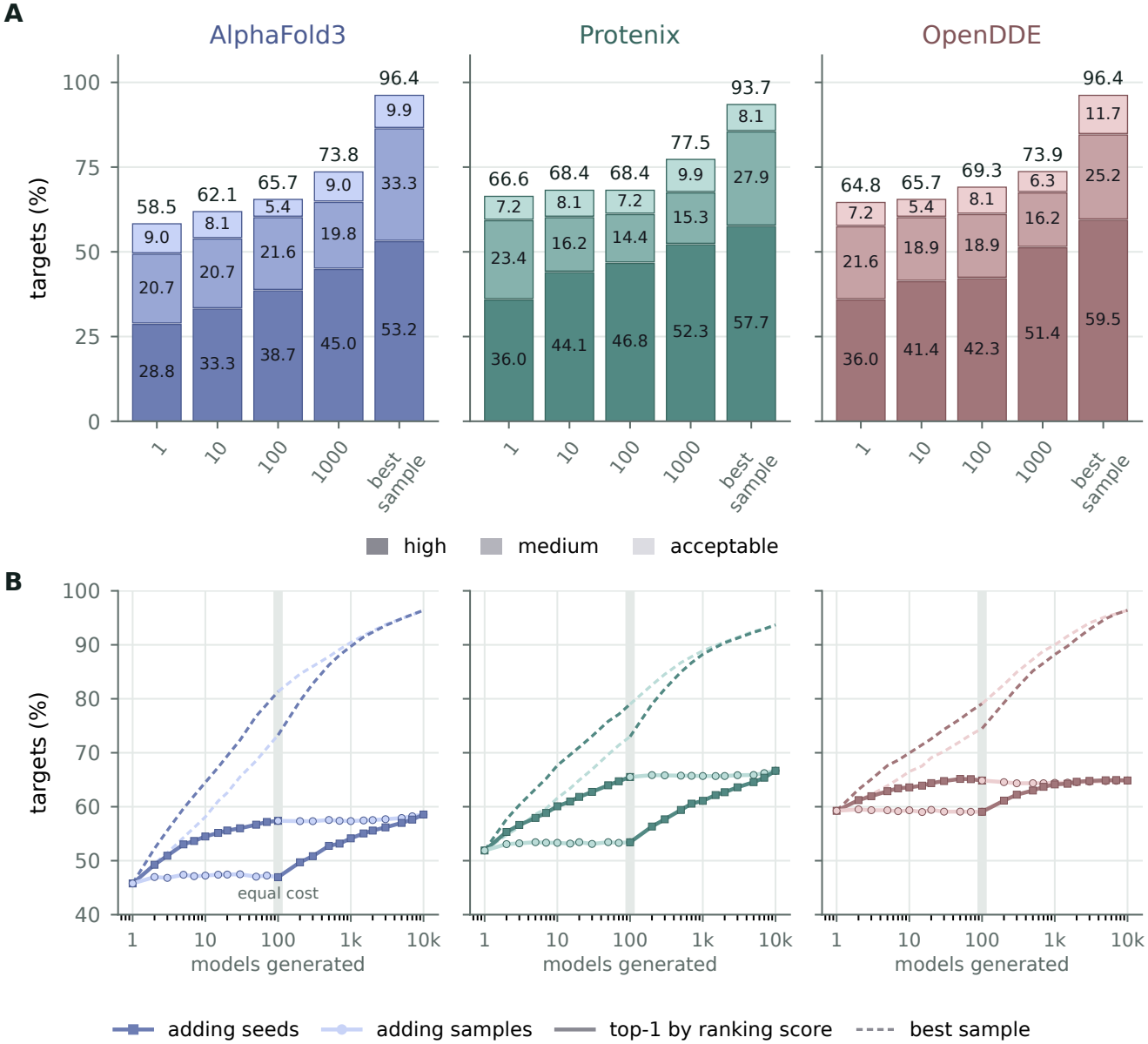
Extensive sampling exposes a gap between generation and selection. **(A)** Fraction of targets for which the top-*N* candidates ranked by each model’s default score contain a CAPRI acceptable-or-better structure. The best sample corresponds to the sampled structure with the highest DockQ among the 10,000 predicted structures. **(B)** Fraction of targets with a CAPRI acceptable-or-better structure as the number of seeds or diffusion samples is increased. Increasing the number of seeds improves both the best sample success rate and ranking performance, whereas increasing the number of diffusion samples within a seed substantially improves the best sample success rate with only limited improvement in ranking performance.

The same gap becomes clearer as the sampling budget is increased along its two axes (Figure A1B). Increasing the number of seeds improves both the best sample success rate and the original confidence performance, whereas increasing the number of diffusion samples within a fixed seed produces a different pattern. The best sample success rate rises substantially as more within-seed samples are generated, while the ranking improves only slightly. Additional within-seed sampling therefore continues to uncover successful poses without a corresponding improvement in their selection. This suggests that the generation–selection gap is especially pronounced among diffusion samples that share the same seed.

### A.4 ReCon implementation and ablations

We evaluate ReCon and two ablations that differ in the structural and sequence information supplied during candidate-specific representation reconstruction (Figure 1).

1. **ReCon (interchain + MSA)**. The full candidate complex is supplied through the template module together with the precomputed MSA features used by Protenix. This preserves candidate-specific interchain geometry during representation reconstruction and constitutes the full ReCon method.
2. **ReCon w/o MSA**. The same full-complex template is supplied through the template module, but MSA features are removed. This ablation retains candidate-specific interchain geometry while removing MSA information.
3. **Intrachain-only ablation**. Each chain of the candidate structure is supplied separately through the template module, with no MSA features. This setting provides per-chain structural information but removes explicit candidate-specific interchain geometry in addition to MSA information.

ReCon and both ablations use the same released Protenix trunk and confidence-head parameters and differ only in the information supplied during construction of the candidate-specific trunk representation. These settings form a nested ablation of the full ReCon method: removing MSA yields the interchain/no-MSA setting, while additionally removing explicit interchain geometry yields the intrachain-only setting. Additional top-*K* ranking results are reported in Table 4.

### A.5 Seed-level trunk dependence of confidence

**Figure A2:**
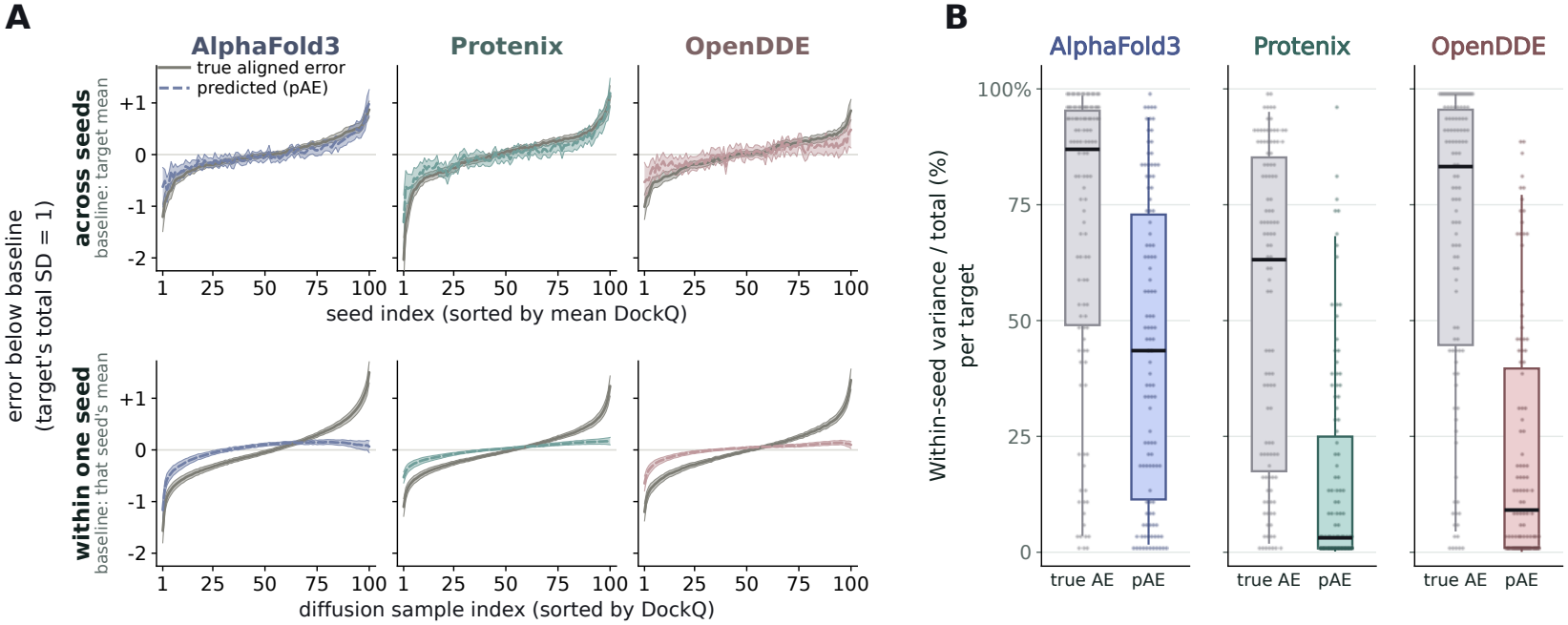
Original confidence shows limited sensitivity to within-seed structural variation. True aligned error (true AE) and predicted aligned error (pAE) are evaluated over the same antibody–antigen interface pairs; true AE is mapped to the AlphaFold3 PAE range for direct comparison (Appendix A.5). **(A)** Co-variation of true AE and pAE with structural quality across seeds, where the trunk representation changes, and within a seed, where it is shared. Seeds or diffusion samples are ordered by DockQ; curves show the mean over 111 targets with 95% bootstrap confidence intervals. **(B)** Fraction of each target’s total variance arising within seeds. Structural error retains substantial within-seed variation, whereas pAE is predominantly determined at the seed level.

To test whether confidence reflects structural differences introduced by diffusion, we compare true aligned error (true AE) with predicted aligned error (pAE) across and within seeds.

True AE is computed for each ordered residue pair in a local backbone frame, without global superposition, and mapped to the AlphaFold3 PAE bins, with errors above 31.5 Å assigned to the final bin. pAE is the corresponding expectation from the model’s predicted PAE distribution. Both quantities are averaged over the same antibody–antigen interface pairs, defined as cross-body residue pairs within 10 Å in the reference structure. Both pair orientations are retained because aligned error is asymmetric. Although pAE is not itself the ranking score, pTM and ipTM—the dominant components of the Protenix ranking score—are derived from the same underlying PAE distribution.

For Figure A2A, quantities are normalized by the target-level standard deviation *σ*_*t*_. Across seeds, each seed is represented by its mean over diffusion samples and ordered by mean DockQ, with *y* = (*µ*_*t*_ *− x*)*/σ*_*t*_, where *µ*_*t*_ is the target mean. Within each seed, samples are ordered by DockQ, with *y* = (*µ*_*s*_ *− x*)*/σ*_*t*_, where *µ*_*s*_ is the corresponding seed mean. Curves show the mean over 111 targets with 95% bootstrap confidence intervals.

Figure A2A shows a clear difference between across-seed and within-seed behavior. Across seeds, true AE and pAE improve together as seeds are ordered by structural quality. Within a seed, however, true AE varies substantially across diffusion samples, whereas pAE remains comparatively flat. This indicates that confidence is less sensitive to candidate-specific structural variation when the trunk representation is shared.

To quantify seed dependence directly (Figure A2B), we compute the fraction of total variation arising within seeds,

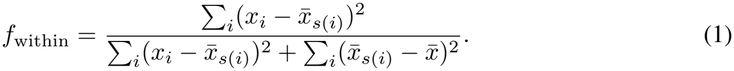

Here, 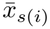 is the mean for the seed containing model *i*, and 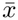 is the target-level mean. Panel B uses the unstandardized Å values, with true AE already mapped to the PAE range as described above. Across all three models, structural error retains substantial within-seed variation, whereas pAE is predominantly determined at the seed level (Figure A2B), consistent with Figure A2A.

The architecture of the confidence head provides a direct way to interpret this seed dependence. Schematically,

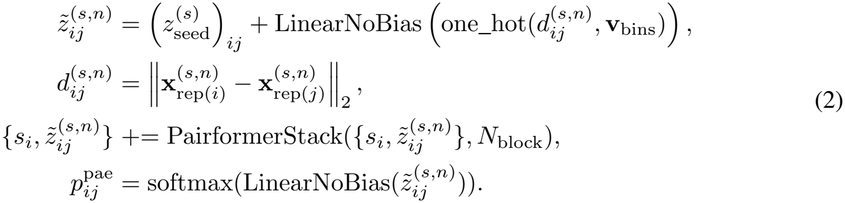

Within a seed, the trunk representation 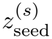 is fixed while the distance embedding 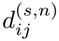 varies across diffusion samples. The weak variation of pAE despite these structural differences suggests that the confidence module has limited sensitivity to candidate-specific structural signals when the trunk representation is shared. Thus, original confidence shows strong seed-level dependence, with comparatively limited sensitivity to differences among sampled structures.

#### Original confidence gains primarily through seed selection

To quantify how this seed dependence translates into ranking behavior, we decompose each model’s target-level top-1 gain over random selection into *seed selection* and *within-seed sample selection*. For each target, let *r* be the CAPRI acceptable+ rate over all 10,000 structures, *k* the seed containing the confidence-selected top-1 structure, *r*_*k*_ the acceptable+ rate within that seed, and *y* ∈{ 0, 1} the label of the selected top-1. Then

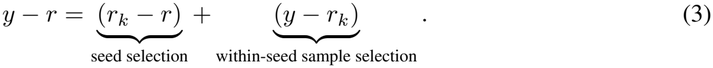

The first term measures whether the selected top-1 falls in a seed with an above-average acceptable+ rate, whereas the second measures improvement over a random draw within that seed. Both are zero in expectation under random selection.

Across all three models, gains over random selection arise primarily from the seed-selection term (Table 1). Seed-selection gains are +13.5, +11.7, and +5.6 percentage points for Protenix, AlphaFold3, and OpenDDE, respectively, whereas within-seed gains are only +1.3, +1.1, and +0.0 points, with all confidence intervals including zero. Thus, within-seed sample selection remains near random across all three models.

### A.6 Representation analysis of structure-informed rescoring

#### A6.1 Epitope signal definition

We define the signal in a pair feature as the amount of interface information it carries for a particular structure. For antigen residue *i*, let

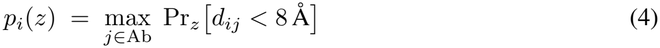

be the contact probability the distogram of *z* places on *i*, maximized over the antibody residues *j*; and for sample *m* let *E*(*m*) be the antigen residues within 8 Å of the antibody in *m*. The *sample epitope signal* is the mean of *p*_*i*_ over that epitope,

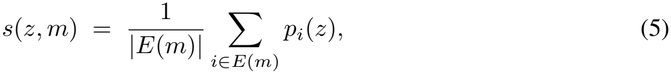

and the *off-epitope signal* is the same mean over the antigen residues outside *E*(*m*). Both are read either on the seed’s original *z* or on the *z* rebuilt with *m* as template; *s* is thus a signal in the pair representation relevant to the interface of sample *m*.

#### A.6.2 Trunk-only rescoring

##### Epitope score

To test whether the reconstructed trunk representation alone is sufficient for rescoring, we directly use the epitope-consistency signal defined in Section A.6.1 as a ranking score. For candidate *m* with the ReCon-reconstructed representation *z*^(*m*)^, we define

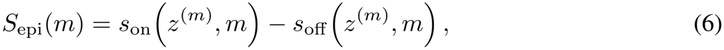

where *s*_on_ and *s*_off_ are the mean 8 Å contact probabilities on and outside the candidate-defined epitope, respectively. All 1,000 candidates for each target are ranked jointly by *S*_epi_. This score uses the same interchain-template + MSA trunk pass as ReCon, but requires neither the confidence head nor additional learned parameters.

The trunk-only score achieves top-1 performance comparable to full ReCon (Figure A3), indicating that most of the rescoring signal is already present in the reconstructed trunk representation.

### A.7 Structure-informed rescoring extends beyond Protenix

To test whether ReCon depends on the pretrained Protenix parameterization, we applied the analogous structure-informed rescoring procedure to AlphaFold3 predictions using AlphaFold3’s own pretrained parameters. ReCon on AlphaFold3 similarly improves top-1 selection both across targets and within seeds (Figure A4), indicating that candidate-conditioned representation reconstruction is not specific to a single pretrained model.

**Figure A3:**
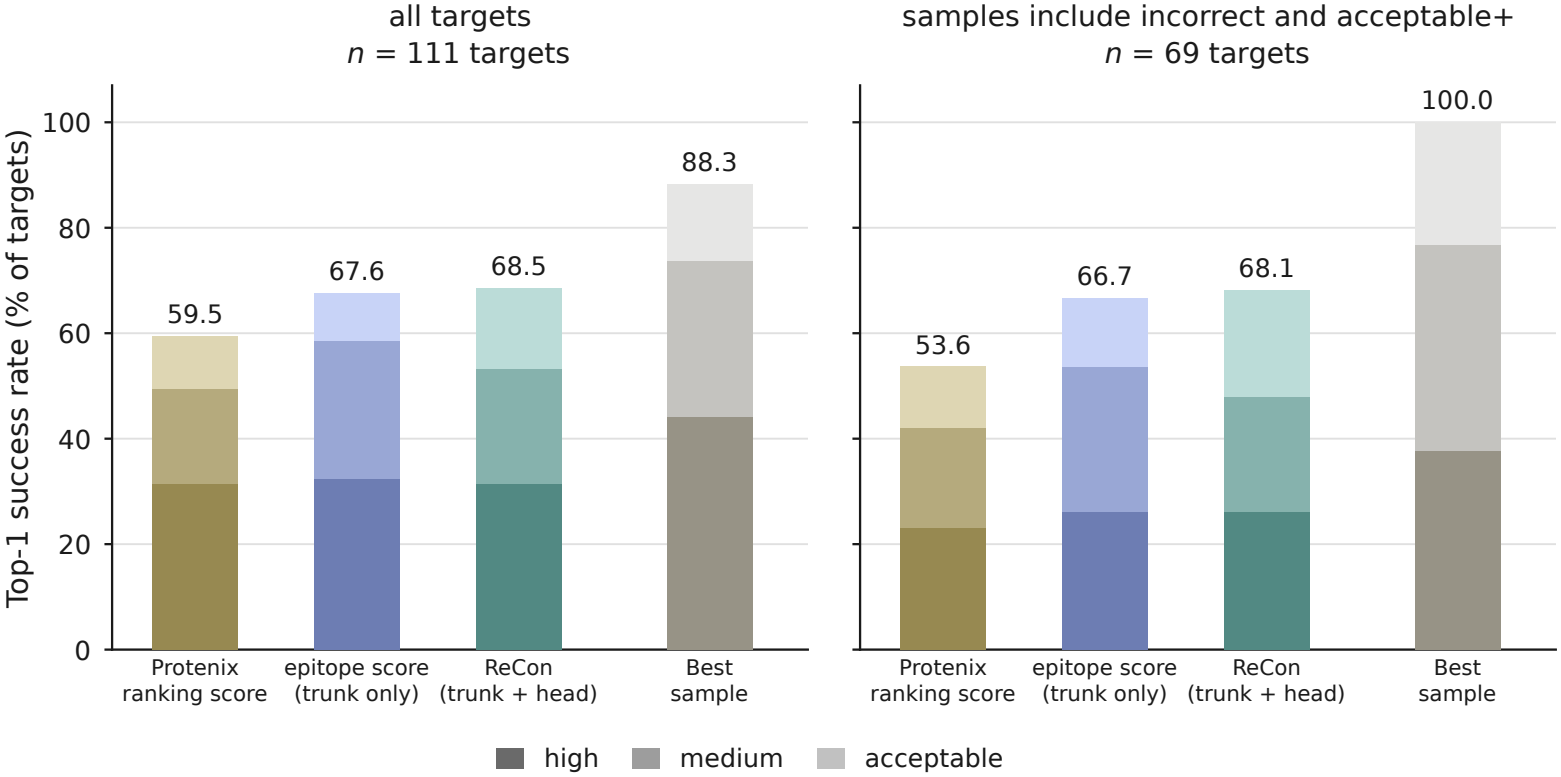
Structure-informed trunk features are sufficient for rescoring. For each antibody–antigen target, all 1,000 predictions are ranked jointly and the top-1 structure is evaluated by CAPRI class. Left, all 111 targets; right, the 69 targets containing both incorrect and acceptable-or-better predictions. Epitope score (trunk only) ranks candidates using the on-minus-off epitope signal from the reconstructed trunk distogram (Eq. 6), whereas ReCon (trunk + head) applies the confidence head to the same interchain-template + MSA trunk representation. The trunk-only score performs comparably to ReCon, indicating that most of the rescoring signal is already encoded in the reconstructed trunk representation. Best sample denotes the sampled structure with the highest DockQ among the 1,000 predictions.

**Figure A4:**
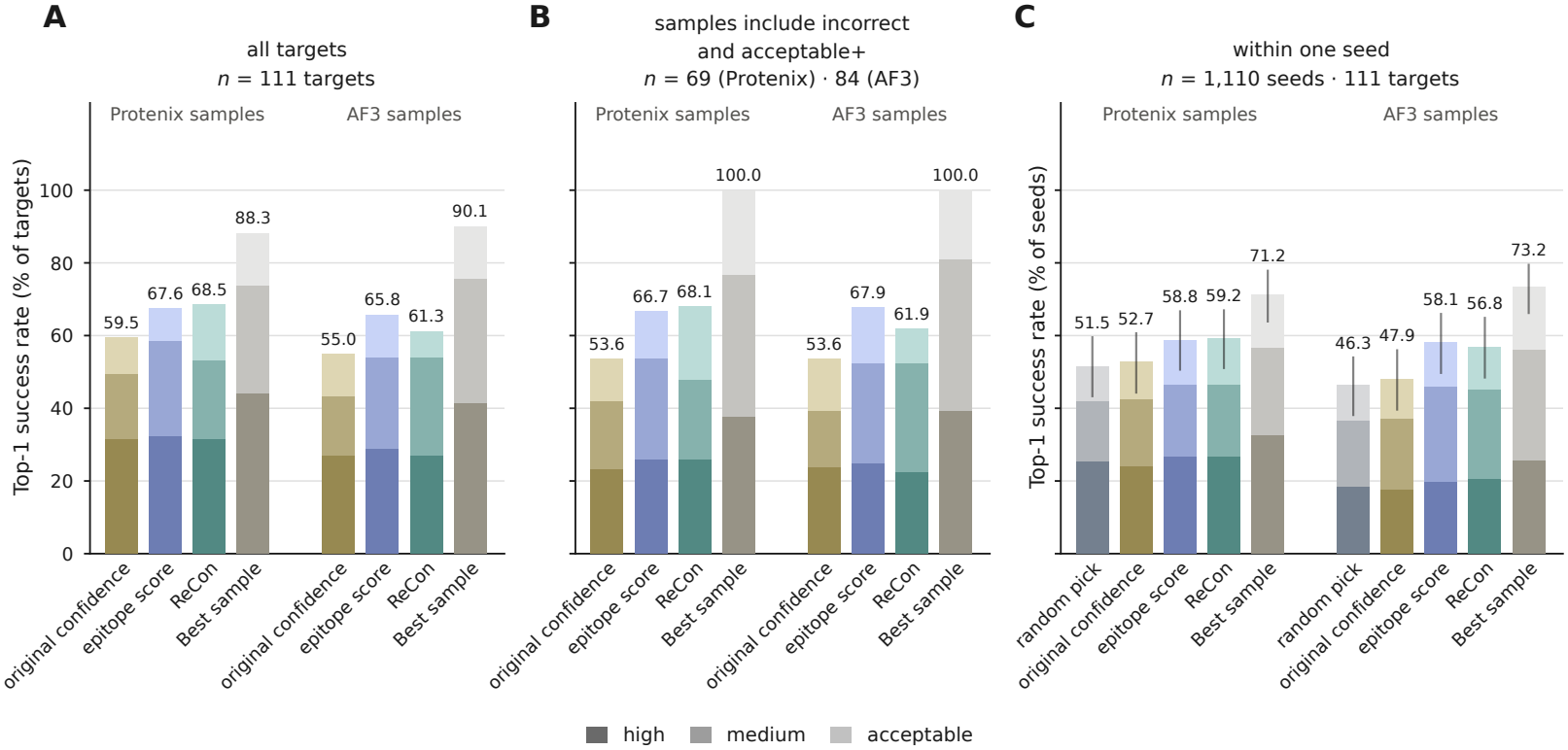
Structure-informed rescoring improves ranking with both Protenix and AlphaFold3. Top-1 success is compared across original confidence, the trunk-only epitope score defined in Section A.6.2, ReCon, and the best available sample for predictions generated by each model. **(A)** Top-1 success across all 111 targets. **(B)** Top-1 success for targets containing both incorrect and acceptable-or-better samples (*n* = 69 for Protenix; *n* = 84 for AlphaFold3). **(C)** Within-seed top-1 success across 1,110 seeds from 111 targets, with 100 diffusion samples ranked per seed. Random pick denotes uniform selection within each seed; whiskers indicate 95% cluster bootstrap intervals. Best sample denotes the highest-DockQ structure within each evaluation pool.

### A.8 Uncertainty-guided rescoring

#### A.8.1 Trunk uncertainty and confidence behavior

##### Trunk uncertainty definition

We summarize uncertainty in the trunk representation over interfacial geometry with a single scalar *H*_iface_, computed per run (one target–seed pair) from the distogram of a single trunk pass. Let *p*_*ij*_ denote the predicted distance distribution between tokens *i* and *j* (C_*β*_; C_*α*_ for glycine) across the 64 distance bins used by Protenix, following the AF3 distogram formulation, with bin 63 corresponding to the *>* 21.69 Å catch-all bin [3]. Writing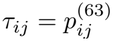, we separate the catch-all bin mass and compute the entropy of the normalized in-range distribution,

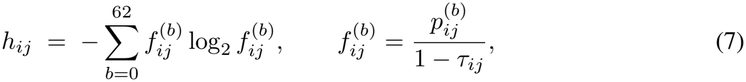

so that *h*_*ij*_ measures uncertainty in the predicted distance conditional on the pair falling outside the catch-all bin. We retain a pair as an *in-range* partner when *τ*_*ij*_ *< τ*_0_ = 0.8. For each antigen residue *i*, we define *e*_*i*_ as the mean of *h*_*ij*_ over its in-range antibody partners; *e*_*i*_ is undefined if no such partners exist. We then rank antigen residues by *γ*_*i*_ = max_*j*_ *π*_*ij*_, where *π*_*ij*_ = Pr(*d*_*ij*_ *<* 8 Å) is the predicted contact probability obtained from the same distogram. Let *P* denote the set of 20 antigen residues with the highest *γ*_*i*_. We then define

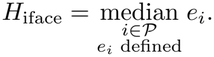

##### Relationship between trunk uncertainty and ranking behavior

To characterize how seed-level trunk uncertainty relates to ranking behavior, we summarize each seed-level trunk representation using *H*_iface_ (Appendix A.8.1). Higher *H*_iface_ is associated with a lower mean confidence score across samples from the same seed, and this relationship persists within individual targets. We next ask whether this low-confidence regime also corresponds to poor candidate selection. Among seeds whose samples span multiple CAPRI classes, higher *H*_iface_ is associated with greater potential for ranking improvement, linking trunk uncertainty not only to confidence magnitude but also to the opportunity for improved selection.

**Figure A5:**
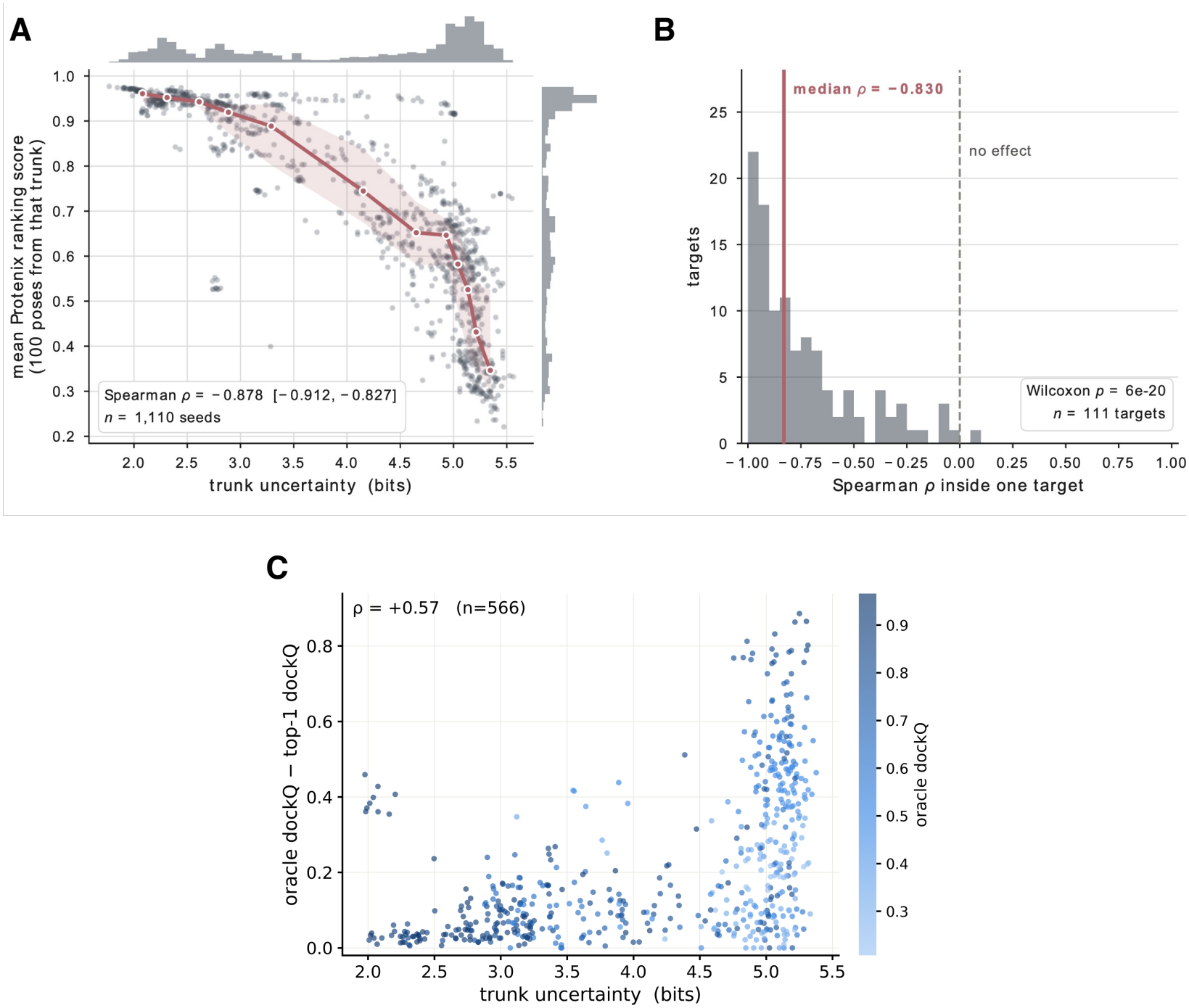
Seed-level trunk uncertainty is associated with lower original confidence and greater opportunity for improved ranking. **(A)** Relationship between *H*_iface_ and the mean Protenix ranking score of 100 samples from each seed (1,110 seeds from 111 targets). Spearman *ρ* = *−* 0.878 (95% CI [*−* 0.912, *−* 0.827]; percentile bootstrap over targets). The line and band show the median and interquartile range within 12 equal-count trunk uncertainty bins. **(B)** Distribution of within-target Spearman correlations across the 10 seeds of each target (median *ρ* = *−* 0.830), showing that the association persists after controlling for target-level differences. **(C)** Relationship between *H*_iface_ and potential for ranking improvement, defined as the DockQ of the best sample minus the DockQ of the sample selected by the original Protenix score. The analysis includes 566 seeds from 90 targets whose samples span at least two CAPRI classes; points are colored by best sample DockQ. Higher uncertainty is associated with greater potential for ranking improvement (*ρ* = +0.57).

#### A.8.2 Trunk uncertainty-guided rescoring pipeline

Using the seed-level trunk uncertainty *H*_iface_ introduced in Appendix A.8.1, we selectively apply structure-informed rescoring. Because *H*_iface_ is computed from the seed-level trunk representation, it is available before any candidate-specific rescoring. However, gating individual seeds would mix original and rescored confidence scores within the same target-level ranking, even though the two scores are not directly comparable without calibration. We therefore apply the gate at the target level: targets whose mean *H*_iface_ across seeds exceeds 4.5 bits are rescored entirely with ReCon, whereas all candidates of the remaining targets retain the original Protenix confidence ranking (Figure 1).

#### A.8.3 Seed-level prioritization

**Figure A6:**
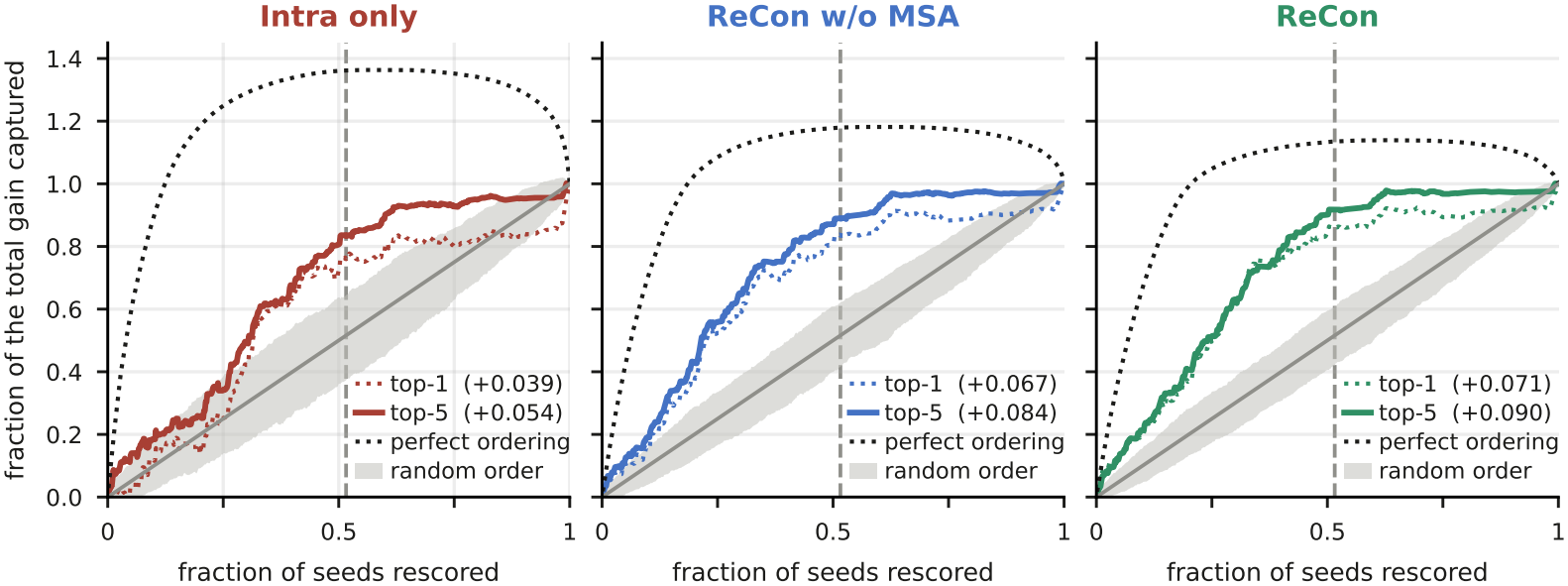
Trunk uncertainty preferentially prioritizes seeds that benefit from rescoring. Normalized cumulative DockQ gain over original Protenix confidence as seeds are progressively rescored in descending order of trunk uncertainty, *H*_iface_, across 566 seeds over 90 targets whose 100 diffusion samples span at least two CAPRI classes. Dotted and solid curves denote top-1 and top-5, with the mean full-rescoring gain per seed shown in parentheses. The gray band shows the 2.5th–97.5th percentiles over 500 random orders, and perfect ordering orders seeds by realized gain. The threshold *H*_iface_ *>* 4.5 bits selects 52% of seeds and recovers 83–92% of the full-rescoring gain. The perfect ordering can exceed 1 because seeds harmed by rescoring are placed last in the ordering.

#### A.8.4 Alternative gate signals

**Figure A7:**
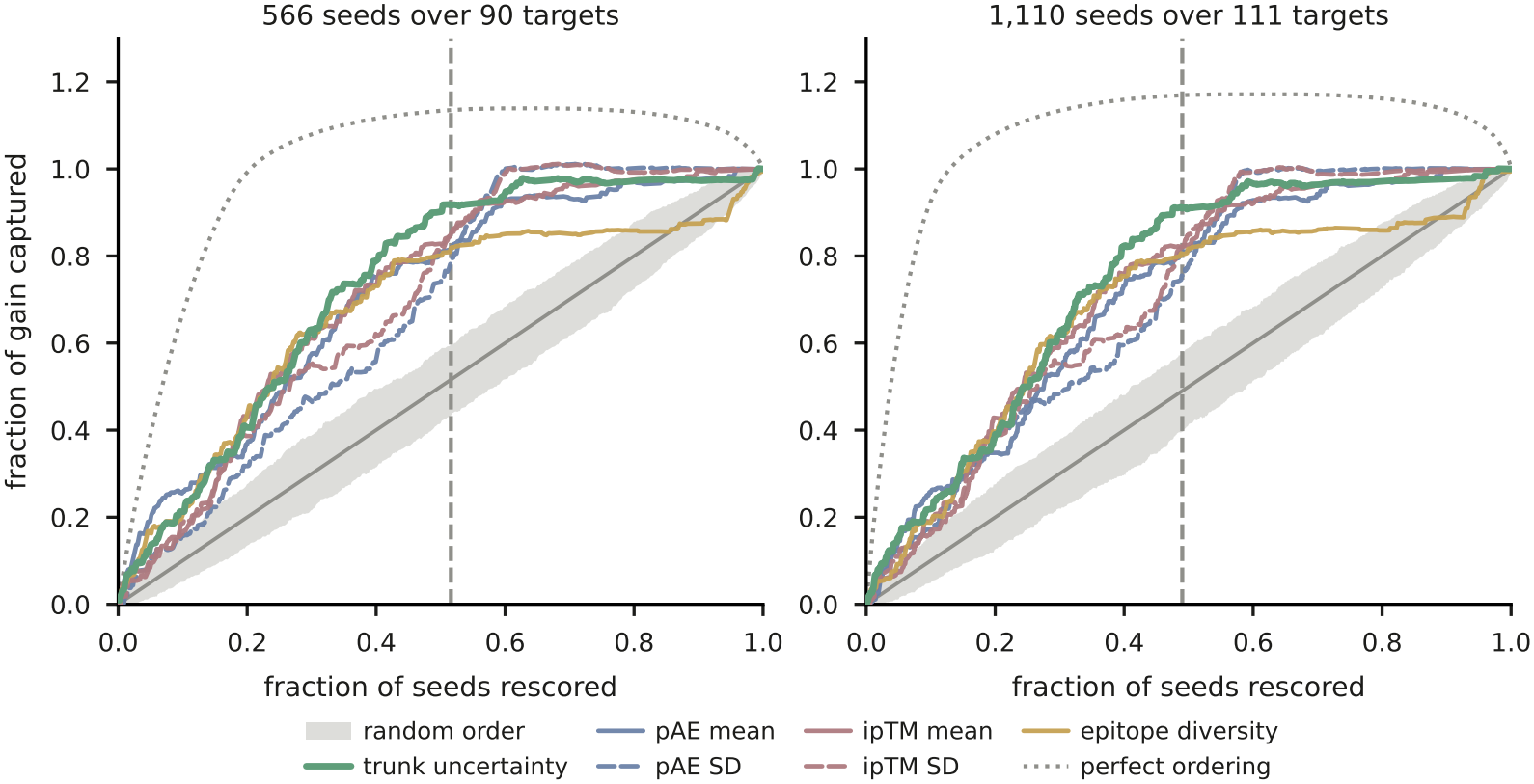
Trunk uncertainty is not the only signal that finds the seeds worth rescoring. Cumulative gain of ReCon over the original Protenix ranking score as seeds are rescored highest-signal first, each curve normalized to its own end point, at top-5; the construction is that of Figure A6. Left, the 566 seeds over 90 targets whose 100 diffusion samples span at least two CAPRI classes, mean gain +0.084 DockQ per seed; right, all 1,110 seeds over 111 targets, +0.046. All six signals are available before any rescoring is run: trunk uncertainty (*H*_iface_); the seed mean and standard deviation of the antibody *×* antigen pAE, averaged over both alignment directions, and of the antibody *×* antigen ipTM; and epitope diversity, the mean pairwise Jaccard distance between the epitopes the 100 samples assert. Each signal is oriented so its more uncertain end is rescored first. Dashed vertical line, the gate: *H*_iface_ *>* 4.5 bits, 52% and 49% of seeds. Band, 2.5th–97.5th percentiles of 500 random seed orders. Perfect ordering orders by realized gain. *H*_iface_ gives the strongest prioritization among the six signals tested. All six sit far outside the 42%–60% a random order reaches.

#### A.8.5 Gate threshold sweeps

#### A.8.6 Computational costs

##### Model passes

Each target carries 1,000 candidates, 100 from each of its 10 seeds. Original Protenix confidence constructs one trunk representation per seed and reuses it across that seed’s 100 candidates. Full structure-informed rescoring instead constructs one trunk representation per candidate: 1,000 trunk passes per target. The trunk uncertainty gate acts at the target level, so a target is either rescored in full or not at all. Thus, at the 4.5-bit cut, it executes rescoring for 54 of the 111 targets. Computing *H*_iface_ itself is free when read from the original trunk pass already used for prediction.

##### Wall-clock and scaling

On an NVIDIA RTX A5000 (24 GB), per-candidate rescoring time increased from 3.7 s for complexes of at most 200 tokens to 160.9 s for those with 900–1,300 tokens (Table 3). Runtime increased by 2.0–2.3× between adjacent approximately 1.5× token-count bins, consistent with the superlinear scaling expected from pairwise representations.

##### What the gate saves

The 4.5-bit gate avoids rescoring 51% of targets and saves 43.5% of the structure-informed rescoring time. Using runtime measurements obtained with the intrachain-only ablation, we estimate that the gate reduces the rescoring cost from 1,310 to 740 A5000 GPU-hours, saving 570 GPU-hours.

### A.9 Comparison with existing scoring methods

#### A.9.1 Top-*K* candidate selection performance

#### A.9.2 Per-target top-1 selection

**Figure A8:**
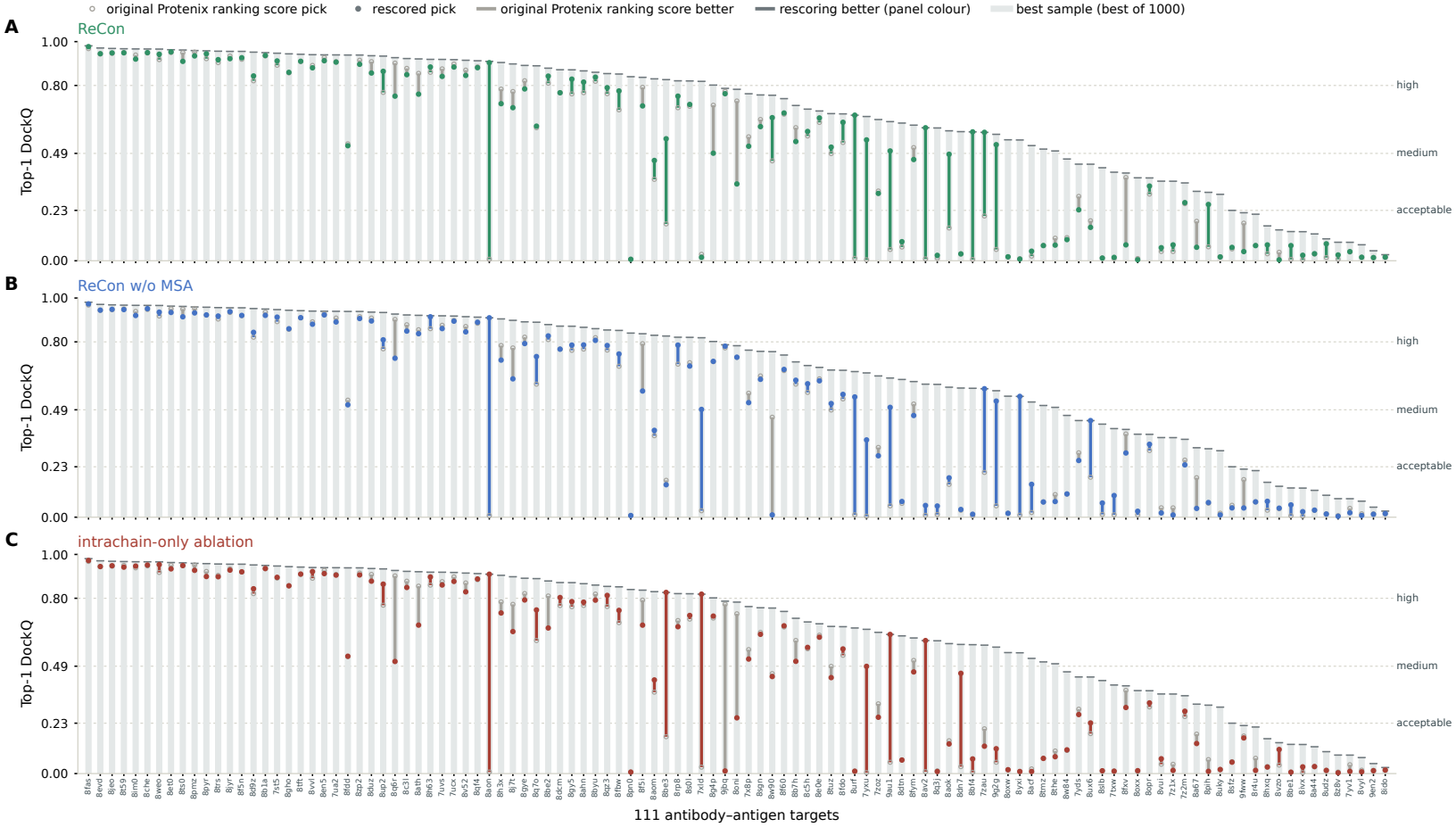
Rescoring frequently changes the top-ranked candidate, with a positive net improvement in DockQ. Top-1 DockQ for ReCon and its two ablations against the original Protenix ranking score over the same 1,000 candidates per target. **(A)** 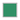ReCon; **(B)** 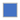ReCon w/o MSA; **(C)** 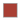intrachain-only ablation. Each column is one of the 111 antibody–antigen targets, ordered by the DockQ of the best sample, identically in all three panels. Open circle, the candidate the original Protenix ranking score selects; filled circle, the candidate selected by the corresponding rescoring method; the joining segment is colored in the panel’s own colour when the configuration selects the better one and 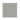 gray when the original does, so its length is the DockQ gained or lost. 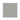 Gray bar, 0 to best sample DockQ, the best of that target’s 1,000 candidates. Dashed lines, DockQ 0.23, 0.49 and 0.80, for orientation only. The three configurations win on 62, 61 and 50 targets, lose on 48, 48 and 61, and tie on 1, 2 and 0 (identical top-1 DockQ), mean +0.041, +0.032 and +0.019 DockQ; the intrachain-only ablation thus raises the mean while winning fewer targets than it loses.

### A.10 Representative rescued examples

**Figure A9:**
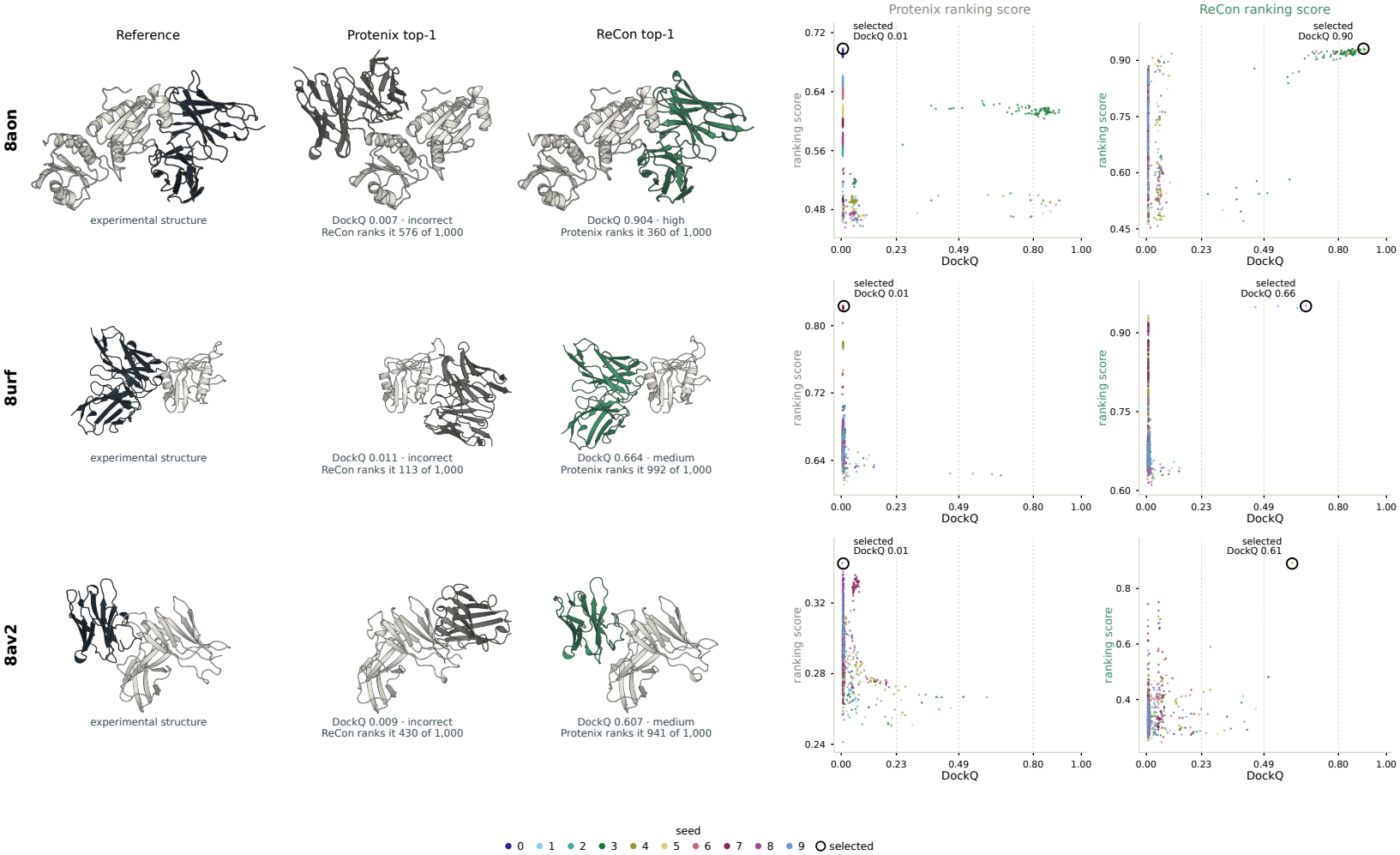
Three targets where rescoring changes an incorrect selection into a correct one. One row per target. Left three panels: the experimental structure, the candidate the original Protenix ranking score puts first, and the candidate ReCon puts first, all superposed on the antigen and rendered at the same orientation and scale, with each panel framed on its own complex. Antigen 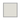 pale; antibody 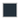 dark for the reference, 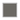 gray for the Protenix selection, 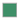 green for the ReCon selection. Right two panels: DockQ on the horizontal axis against each scorer’s ranking score on the vertical axis, for all 1,000 candidates of the target (10 seeds *×* 100 diffusion samples), colored by seed, so one seed is a vertical cluster whose vertical extent reflects within-seed score variation. Each scorer selects the topmost point, ringed. The two score axes carry different scorers on different scales and are not comparable between panels; DockQ, which is shared, is the common horizontal axis. For PDB IDs 8aon, 8urf and 8av2 the Protenix selection has DockQ 0.007, 0.011 and 0.009 and the ReCon selection 0.904, 0.664 and 0.607; Protenix ranks those three candidates 360th, 992nd and 941st of 1,000. For 8urf and 8av2 the candidate ReCon selects is the best of that target’s 1,000; for 8aon it is within 0.006 DockQ of the best. Acceptable candidates are not scarce in the same way across the three: 96 of 1,000 for 8aon but only 4 and 18 for 8urf and 8av2. In every Protenix panel the candidates of a seed collapse into a narrow vertical band and the highest-scoring ones sit at DockQ near zero; rescoring stretches those bands roughly two- to fourfold in score (mean within-seed standard deviation 0.042 *→*0.113, 0.018 *→*0.042 and 0.016 *→*0.063) and lifts the high-DockQ candidates to the top of the panel.

### A.11 Resolution limits of candidate discrimination

To characterize the resolution limit of structure-informed rescoring, we examined how pairwise ordering accuracy depends on the DockQ difference between candidates. Pairwise discrimination depended more strongly on candidate separation than on absolute DockQ, and a similar pattern was observed at the target level (Figure A10).

**Figure A10:**
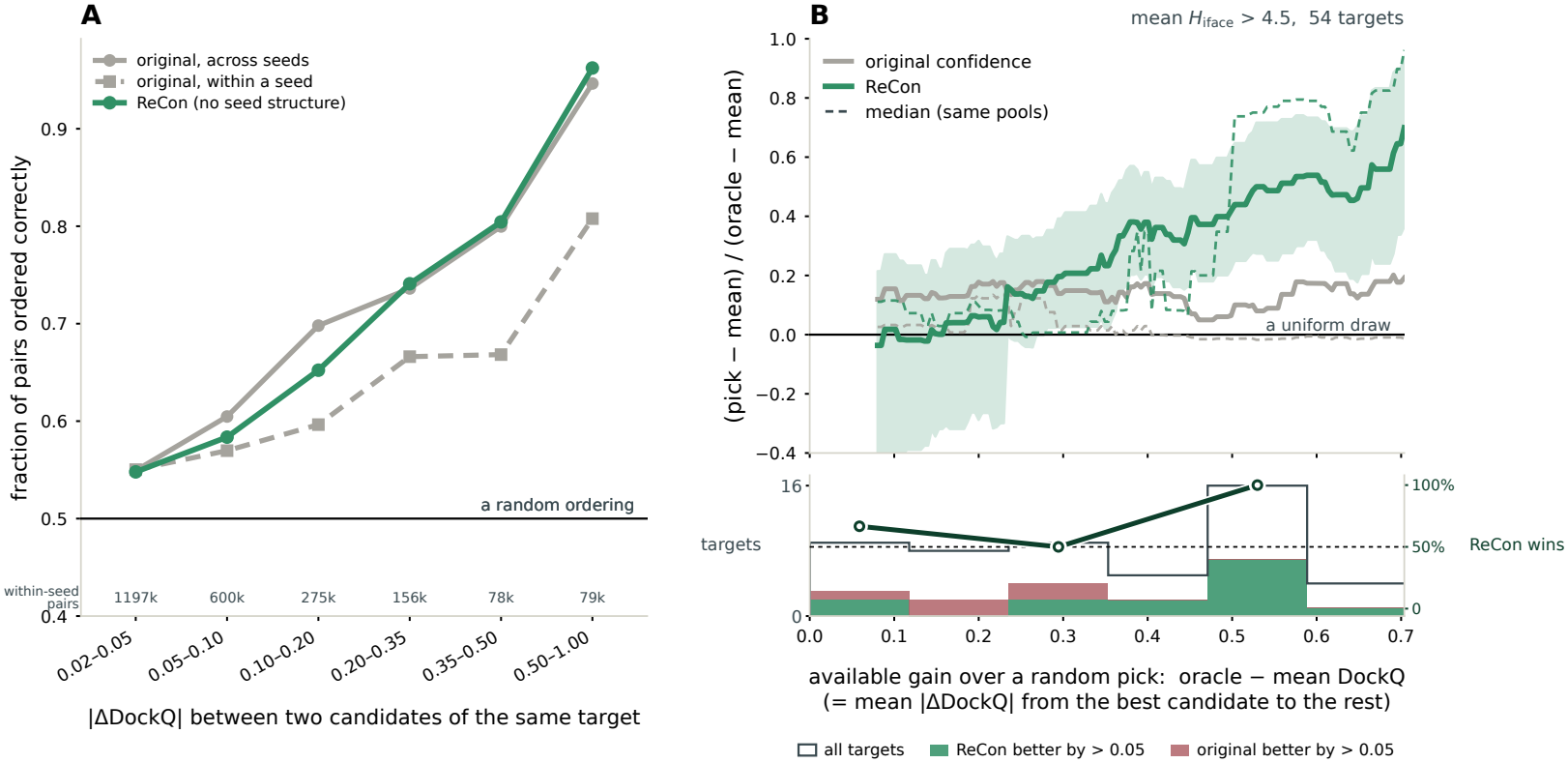
ReCon is most effective when candidates are well separated in quality. **(A)** Pairwise ordering accuracy as a function of the absolute DockQ difference between candidate pairs from the same target, over all 111 targets (3.06 *×* 10^7^ pairs after exclusion; within-seed counts per bin under the axis). The original confidence is split into pairs from the same seed and pairs from different seeds, because it runs the trunk once per seed and reuses that representation for the seed’s 100 samples; ReCon rebuilds a representation from every candidate, so its pairs are kept as one population. Pairs with | ΔDockQ | *<* 0.02 are excluded; the horizontal line indicates random ordering. All three curves provide limited discrimination among similar-quality candidates and improve as the DockQ difference becomes larger. ReCon tracks the original confidence’s across-seed curve closely, while the original’s within-seed curve falls well below both above |ΔDockQ| *≈* 0.10: the two scorers discriminate comparably, and ReCon’s advantage comes from applying that ability to every candidate rather than only across seeds. **(B)** Target-level ranking performance as a function of candidate-pool separation, defined as the DockQ of the best sample minus the mean DockQ of all samples, for the 54 high-uncertainty targets with mean *H*_iface_ *>* 4.5 bits. Ranking performance is normalized as 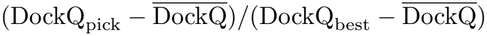, where 0 corresponds to the expected performance of a uniform random pick and 1 to selecting the best sample. Curves show local means with target-level bootstrap intervals; dashed curves show local medians. ReCon performance increases with candidate-pool separation, from 0.12 for closely spaced candidate pools to 0.76 for well-separated pools, whereas original confidence remains between 0.01 and 0.19. The gain from rescoring is concentrated in targets whose samples differ substantially in quality. The lower strip summarizes the distribution of candidate-pool separation and whether ReCon or the original confidence yields the better top-1 DockQ.

